# Survivorship bias in single-cell CRISPR perturbation studies

**DOI:** 10.64898/2026.12.13.773773

**Authors:** Thai Huu Loc Tran, Thi Van Nguyen

## Abstract

**Background:** Single-cell CRISPR interference screens profile cells several days after a gene has been silenced. When the target gene is required for growth, cells with the most complete knockdown divide less or die before capture. This study aimed to measure this survivorship bias and to bound its contribution to the reported responses of essential genes.

**Results:** In K562 cells screened with identical guides at day 6 and day 8, the downstream transcriptional response of the most essential quartile of genes at day 8 was 0.68 times its day 6 magnitude (95% confidence interval 0.64 to 0.74), compared with 0.91 for the least essential quartile. Their on-target knockdown fell from 76% to 63%, and a timecourse harvested on a single day reproduced this weakening in surviving cells. A trimming bound showed that, for the most essential genes, selective survival alone could explain a median of 13% to 99% of the transcriptional shift in five of seven screens across six cell lines, compared with 0% for non-essential genes. Genes labelled buffered by three dose-response methods showed a larger decrease in on-target knockdown between timepoints than other genes with the same essentiality. In a 24-hour drug atlas, cell numbers did not track independent viability measurements.

**Conclusions:** Because single-cell CRISPR interference screens profile the cells that survive, they underestimate the downstream transcriptional responses of essential genes, and part of the dose-response labels assigned to these genes can reflect selection. Reporting cell depletion and a selection bound for each perturbation would separate response from selection.

## Background

Pooled CRISPR screens with a single-cell transcriptomic readout link each guide RNA to the expression profile of the cell that carries it [1-4]. In CRISPR interference screens, a catalytically inactive Cas9 fused to a transcriptional repressor silences the target gene at its promoter [5-7]. The method has grown from screens of a few dozen transcription factors to genome-scale atlases [8-11]. The three screens of Replogle and colleagues profiled more than 2.5 million cells, including a K562 screen that targeted every expressed gene [12]. Screens of essential genes now cover RPE1, HepG2 and Jurkat cells [12, 13], and the X-Atlas/Orion resource profiled genome-wide CRISPR interference in HCT116 and HEK293T cells [14]. These atlases are used to assign functions to genes [15-17], to group genes into complexes and pathways [12, 18], and to train models that predict the transcriptional response to a perturbation that has not been measured [19-24].

Each of these uses assumes that the profiled cells represent all cells that received a given guide. Cells are, however, captured several days after transduction, at day 6 to day 8 in the K562 and RPE1 screens [12], to allow the target protein to be depleted. When the target gene is needed for growth, cells with the most complete knockdown stop dividing or die during this interval [6, 25-27]. The cells that remain are then enriched for incomplete knockdown and for cell states that tolerate the perturbation. Replogle and colleagues reported that the size of the transcriptional response of a perturbation correlated with its growth defect [12]. Song and colleagues noted that single-cell profiling records only the cells that survive a perturbation of an essential function [28]. The same structure appears in the analysis of aircraft that returned from combat [29]. In econometrics and epidemiology it is called selection bias or truncation by death, because the outcome is observed only in individuals who survive to be measured [30-35].

Selection of this kind can distort the measured response in two directions. Removing the cells with the largest response moves the mean expression of the remaining cells back towards the control state, so that the downstream response of essential genes is underestimated. Retaining cells in a particular state can, in contrast, produce a shift between perturbed and control cells that reflects which cells survived and not how they responded [36, 37]. The second direction matters for methods that classify the dose-response of each gene from the knockdown level of single cells [27, 28, 38, 39]. These methods classify a gene as buffered when its transcriptional response appears only at near-complete knockdown, which is the subpopulation that selection depletes. The size of either distortion in published screens has not been reported, and atlases are distributed without any measure of how much of each response could arise from selection.

Two kinds of evidence can measure the bias without new experiments. When the same guides are profiled at two timepoints, selection predicts that on-target knockdown and the downstream transcriptional response weaken over time for essential genes and stay constant for non-essential genes. When only one timepoint exists, a trimming bound developed for attrition in randomised experiments [40-42] addresses a more specific question. If a perturbation leaves a fraction S of cells alive, the bound gives the largest difference between perturbed and control cells that could arise if the survivors were the most extreme fraction S of cells that otherwise resembled the controls. The ratio of this bound to the observed difference is the fraction of the difference that selective survival alone could explain. This study aimed to measure survivorship bias in single-cell CRISPR interference screens and to bound its contribution to the reported downstream transcriptional responses of essential genes.

## Results

### The downstream response to knockdown of essential genes is smaller at day 8 than at day 6 in K562 cells

Fig. 1 summarises the screens, comparisons and readouts of this study. If cells with near-complete knockdown of an essential gene stop dividing or die over time, the cells profiled later with the same guides should carry weaker on-target knockdown and a smaller downstream response. Non-essential genes should show no such change. We tested this prediction in the K562 essential-gene screen (day 6) and the K562 genome-wide screen (day 8), which were performed by the same group in the same cell line [12]. In total, 2,062 of the 2,063 genes present in both libraries were targeted by an identical pair of guides. To avoid choosing and measuring genes in the same cells [43], the downstream response of each perturbation was defined on the 200 genes that changed most in one half of the day 6 cells, and its magnitude was measured in the other half at day 6 and in the cells profiled at day 8 (Methods). Among 1,235 perturbations with a reproducible response at day 6, the day 8 response was smaller for genes with a more negative Chronos gene effect in K562 cells [44] (a more negative value means a larger requirement for growth) (Fig. 2c). For the most essential quartile of genes (median Chronos -1.89), the day 8 response was 0.68 times the day 6 response (95% CI 0.64 to 0.74). The ratio was 0.85 in the second quartile and 0.91 in the third and fourth quartiles (median Chronos -0.38 in the fourth). The rank correlation between this ratio and Chronos was 0.25 (P = 1.0 × 10^-18^). The association remained after adjustment for the day 6 response magnitude and the day 6 on-target knockdown (0.13 change in log ratio per unit of Chronos, 95% CI 0.08 to 0.18, P = 1.4 × 10^-7^). When the two halves of the day 6 cells were compared with each other, the median ratio was 1.00 and did not vary with Chronos (rank correlation 0.03, P = 0.31). The trend therefore does not arise from the way the response was measured (Fig. 2c).

**Figure 1.**
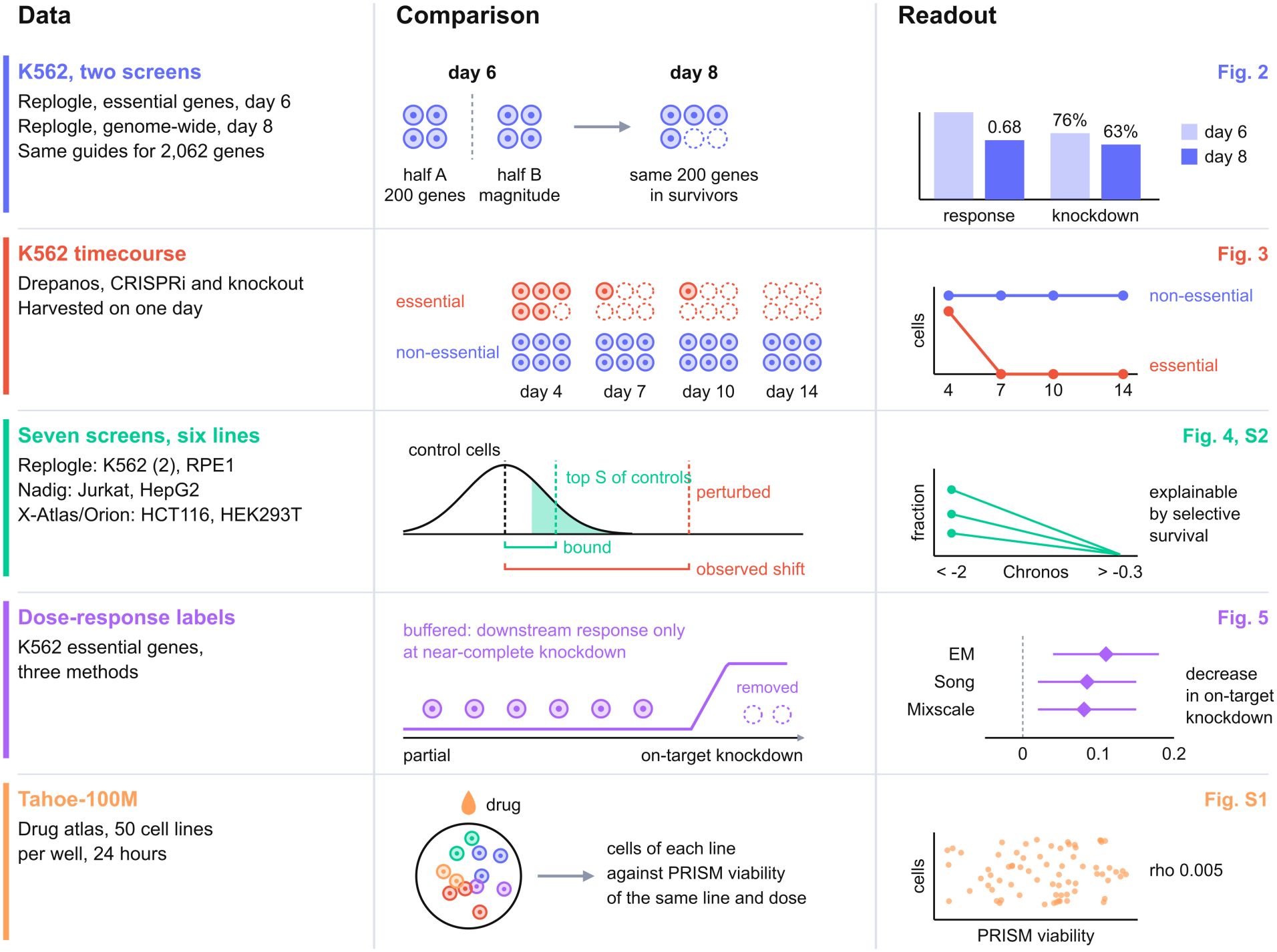
Study design. Each row shows one analysis: the data set (left), a diagram of the comparison (middle) and a sketch of the readout with the figure that reports it (right). Filled circles are cells present at sampling and dashed circles are cells removed by selection. Row 1, two K562 screens with identical guides. The 200 genes that change most are chosen in one half of the day 6 cells, and the response on these genes is measured in the other half and in the day 8 cells. Row 2, a timecourse in which samples from four days after transduction were harvested together. Row 3, the trimming bound. Control cells are scored along the signature of a perturbation (black curve). The bound (green bracket) is the mean of the top fraction S of control scores (shaded) minus the mean of all control scores, and its ratio to the observed shift (red bracket) is the fraction explainable by selective survival. In the readout, each line is one of three screens drawn, and more negative Chronos values mean a larger requirement for growth. Row 4, genes labelled buffered respond only at near-complete on-target knockdown (purple curve), where cells are removed. Row 5, cells per line in a drug atlas compared with PRISM viability. The readout plots are sketches, and the numbers marked in them are taken from Figs. 2 to 5 and Additional file 1: Fig. S1. S, surviving fraction of cells.

**Figure 2.**
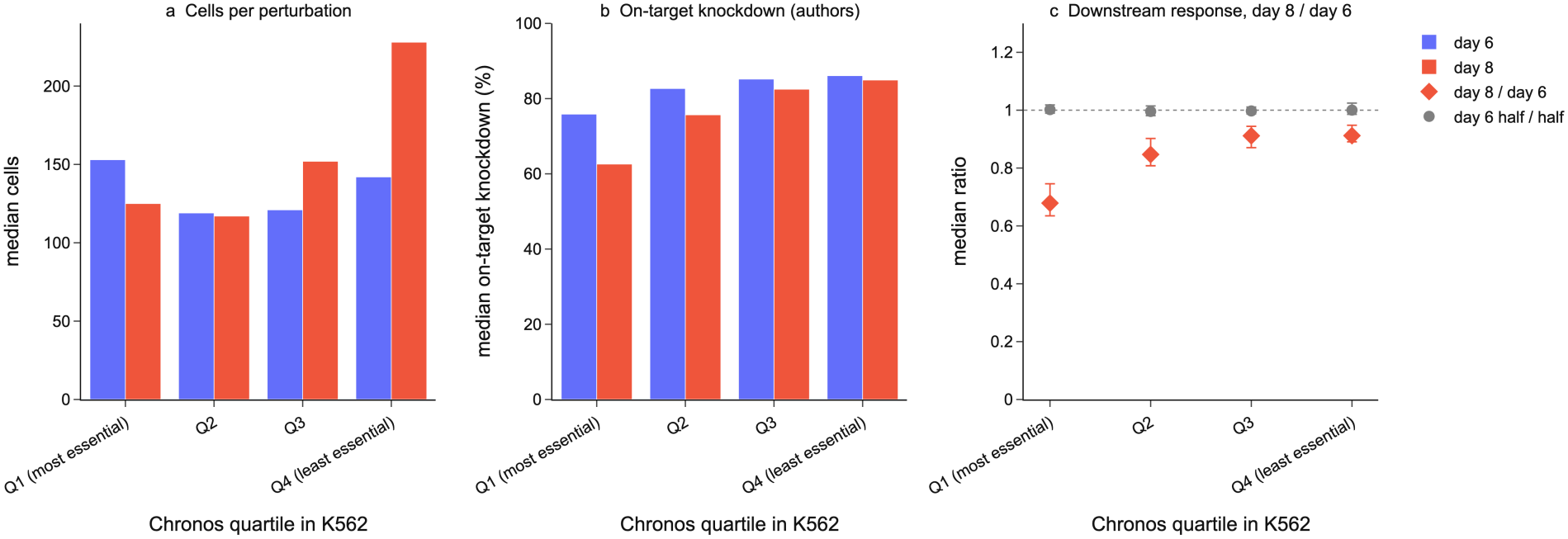
Downstream response and on-target knockdown in K562 cells at day 6 and day 8. Perturbations present in the K562 essential-gene screen (day 6) and the genome-wide screen (day 8), grouped by quartile of the Chronos gene effect in K562 (Q1, most essential). **a** Median number of cells per perturbation. **b** Median on-target knockdown reported by the authors of the screens. **c** Median ratio of the day 8 to the day 6 downstream response magnitude, measured on the 200 genes that changed most at day 6 (diamonds) and median ratio between two halves of the day 6 cells (circles), with 95% confidence intervals from 1,000 bootstrap samples. n = 1,235 perturbations in **a** and **c**, 1,900 genes in **b**.

The day 8 screen held fewer cells for the most essential genes (median 125 cells per perturbation, against 228 for the least essential quartile), whereas the day 6 screen did not (153 and 142 cells) (Fig. 2a). The on-target knockdown reported by the authors of the screens [12], measured as the reduction of the target mRNA, fell between day 6 and day 8 for essential genes. It went from 76% to 63% in the most essential quartile and from 86% to 85% in the least essential quartile (rank correlation between the change and Chronos -0.30, P = 7.8 × 10^-40^, 1,900 genes) (Fig. 2b). Because the guides were identical, the smaller on-target knockdown at day 8 indicates that cells with near-complete knockdown of essential genes had stopped dividing or died, leaving cells with partial knockdown.

### On-target knockdown weakens in surviving cells within a single experiment

The K562 comparison relies on two screens that differ in batch as well as in time, so the observed attenuation could reflect batch differences. If it reflects selective survival, the same weakening of on-target knockdown should appear when several timepoints are harvested and sequenced together. To test whether the weakening holds within a single batch, we analysed the timecourse of Drepanos and colleagues [45], in which K562 cells transduced 4, 7, 10 and 14 days earlier were harvested and sequenced together, with guides against two essential genes (RPL9 and DCAF13) and 23 non-essential genes (Methods). Guides against the essential genes held 0.80 times the cells of non-essential guides at day 4 in CRISPR interference and 0.68 times in CRISPR knockout. Most essential guides had no cells left by day 7 in CRISPR interference and by day 14 in knockout (Fig. 3a). In the essential-gene guides that still had at least 10 cells, the CRISPR interference on-target knockdown weakened from a log2 fold change of -1.85 at day 7 (three guides) to -0.66 at day 14 (two guides). The knockdown of non-essential targets remained between -2.08 and -1.93 over the same days (Fig. 3b). On-target knockdown therefore weakened in surviving cells within one batch, as in the K562 comparison, although the late timepoints rest on two or three surviving guides.

**Figure 3.**
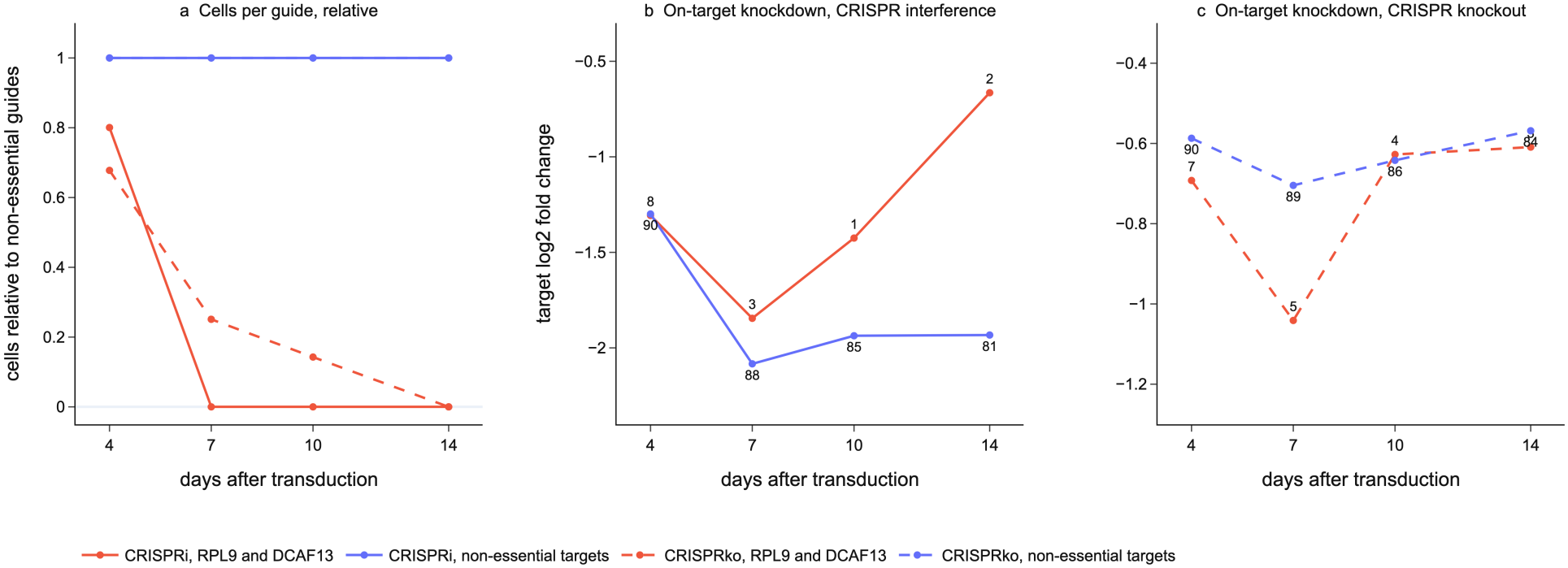
Cell numbers and knockdown over a timecourse harvested on one day. K562 cells from the timecourse of Drepanos and colleagues, sampled 4, 7, 10 and 14 days after transduction and harvested on the same day. Red, guides against the essential genes RPL9 and DCAF13. Blue, guides against 23 non-essential genes. Solid lines, CRISPR interference. Dashed lines, CRISPR knockout. **a** Median cells per guide relative to non-essential guides of the same modality and day. **b, c** Median on-target knockdown, as the log2 fold change of the target gene, in guides with at least 10 cells, for CRISPR interference (**b**) and CRISPR knockout (**c**). Numbers next to the points give the number of guides.

### Selective survival could explain a third or more of the transcriptional shift of essential genes

Comparing timepoints measures selection directly, but most published screens sample a single timepoint. In such screens, the number of cells per perturbation relative to non-essential perturbations estimates the surviving fraction S, in the same way that pooled fitness screens infer essentiality from the depletion of guides [46]. This number decreased with essentiality in every genome-wide screen. In the X-Atlas/Orion screens, perturbations of genes with a Chronos effect below -2 held 0.36 (HCT116) and 0.22 (HEK293T) times the cells of non-essential perturbations, compared with 0.65 in the K562 genome-wide screen (Additional file 1: Fig. S2).

**Additional file 1: fig S2.**
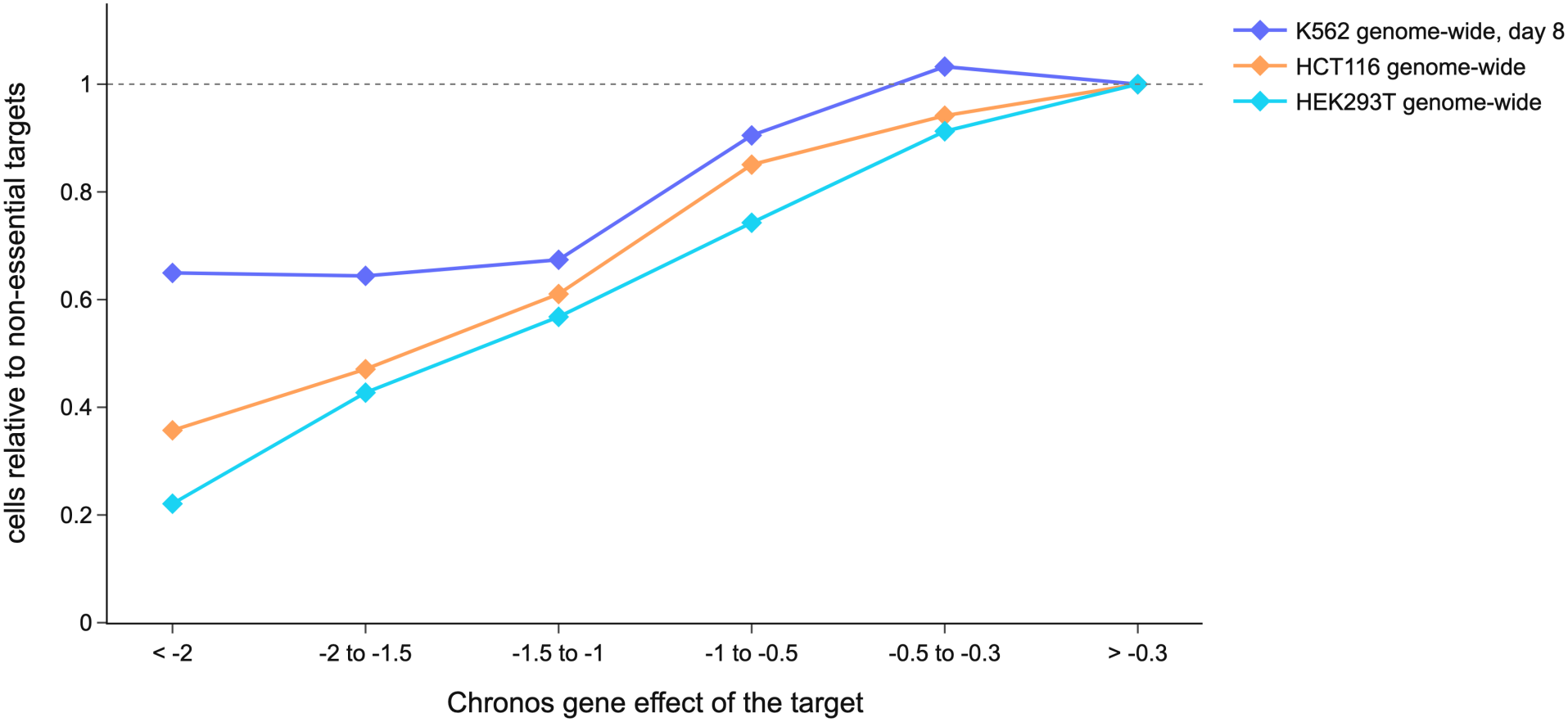
Cells per perturbation by essentiality in genome-wide screens. Median number of cells per perturbation relative to non-essential perturbations, within bins of the Chronos gene effect, for the K562 genome-wide screen and the X-Atlas/Orion screens of HCT116 and HEK293T.

Across seven screens in six cell lines, the fraction of the observed transcriptional shift explainable by selective survival, estimated with the trimming bound [40] (Methods), rose with essentiality in five screens (Fig. 4). For genes with a Chronos effect below -2, the median explainable fraction was 0.24 in the K562 genome-wide screen (95% CI 0.19 to 0.28) and 0.38 in RPE1 (0.32 to 0.46). It was 0.13 in Jurkat (0.05 to 0.27), 0.38 in HCT116 (0.31 to 0.47) and 0.99 in HEK293T (0.73 to 1.00). The median explainable fraction was 0 for genes with a Chronos effect above -0.3 in all seven screens. The rank correlation between the explainable fraction and Chronos ranged from -0.26 (RPE1, P = 6.1 × 10^-31^) to -0.11 (HEK293T, P = 8.8 × 10^-14^). Two screens showed no gradient, the K562 essential-gene screen sampled at day 6 and the HepG2 screen, which had the fewest cells per perturbation (median 45 for non-essential perturbations). In HEK293T, which has no Chronos profile of its own, essentiality was taken as the median over all screened lines, and the median knockdown was smaller than in HCT116. Its estimates are therefore the least precise of the seven screens.

**Figure 4.**
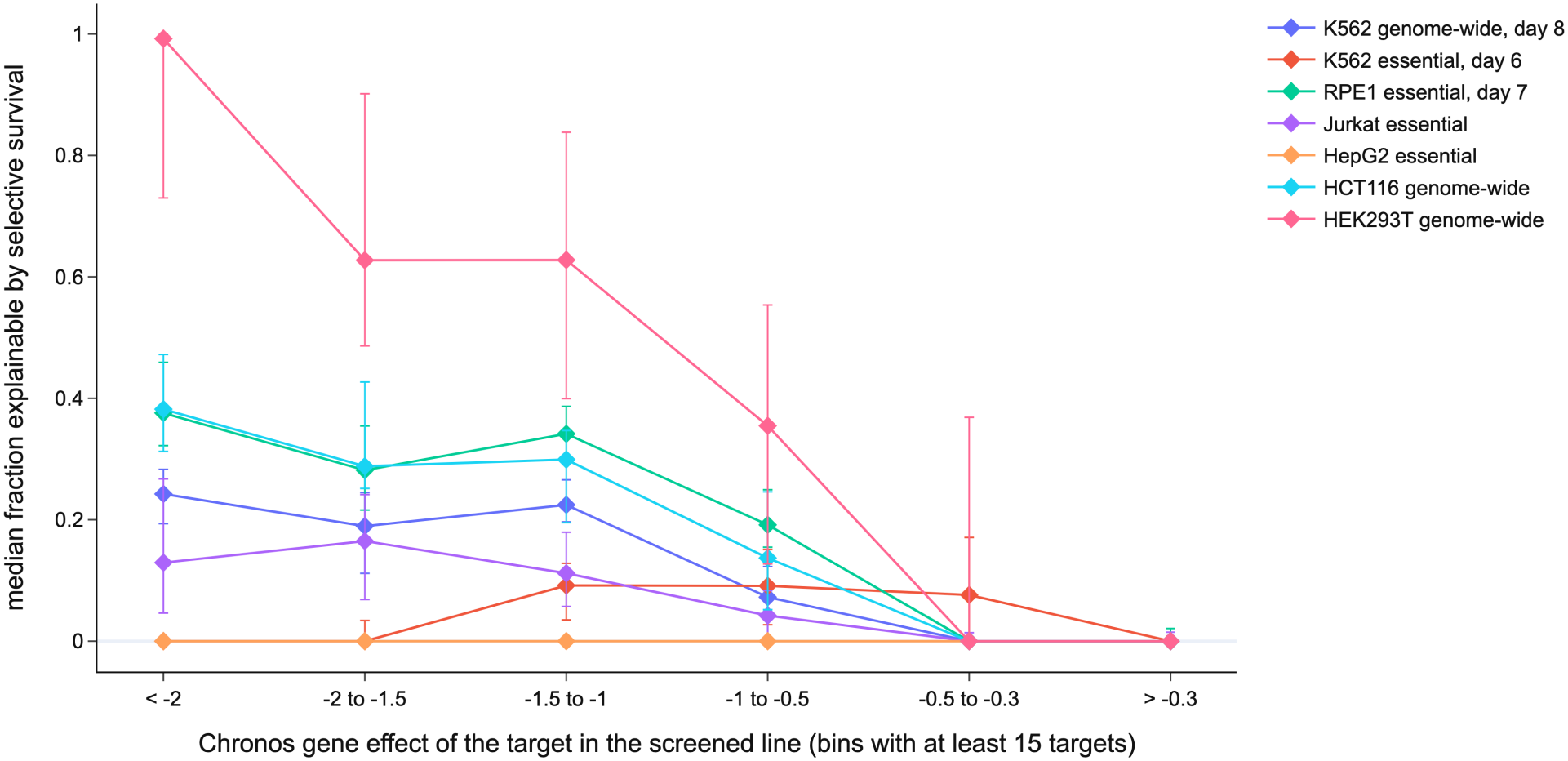
Fraction of the transcriptional shift explainable by selective survival, by essentiality. For each screen, the median fraction of the observed transcriptional shift of a perturbation that selective survival alone could explain, within bins of the Chronos gene effect of the target. Bars show 95% confidence intervals from 1,000 bootstrap samples. Bins with fewer than 15 perturbations are omitted. Essentiality for HEK293T is the median over all lines in DepMap.

### On-target knockdown decreases more between timepoints for genes labelled buffered

Dose-response methods label a gene buffered when its downstream response appears in cells with near-complete on-target knockdown and not at intermediate knockdown [28, 38, 47]. For an essential gene, the cells with near-complete knockdown are the cells that stop dividing or die between sampling days. If selection shaped these labels, on-target knockdown should decrease more between day 6 and day 8 for buffered genes than for other genes with the same essentiality. In the K562 essential-gene screen, this was the case for all three methods after adjustment for Chronos essentiality and day 6 characteristics of each perturbation (Methods, Fig. 5a). The difference in log2 fold change was 0.11 for a joint expectation-maximisation model (95% CI 0.04 to 0.18, P = 0.002) [47], 0.085 for the perturbation score of Song and colleagues (95% CI 0.02 to 0.15, P = 0.007) [28] and 0.081 for Mixscale (95% CI 0.02 to 0.15, P = 0.015) [38]. Genes labelled buffered by the joint model also had a smaller ratio of the day 8 to the day 6 response (difference -0.11, 95% CI -0.18 to -0.03, P = 0.005) (Fig. 5b). Genes labelled buffered and genes labelled sensitive did not differ in their surviving fraction after adjustment for Chronos. These results fit a model in which genes labelled buffered lose their cells with near-complete knockdown faster than other genes with the same essentiality.

**Figure 5.**
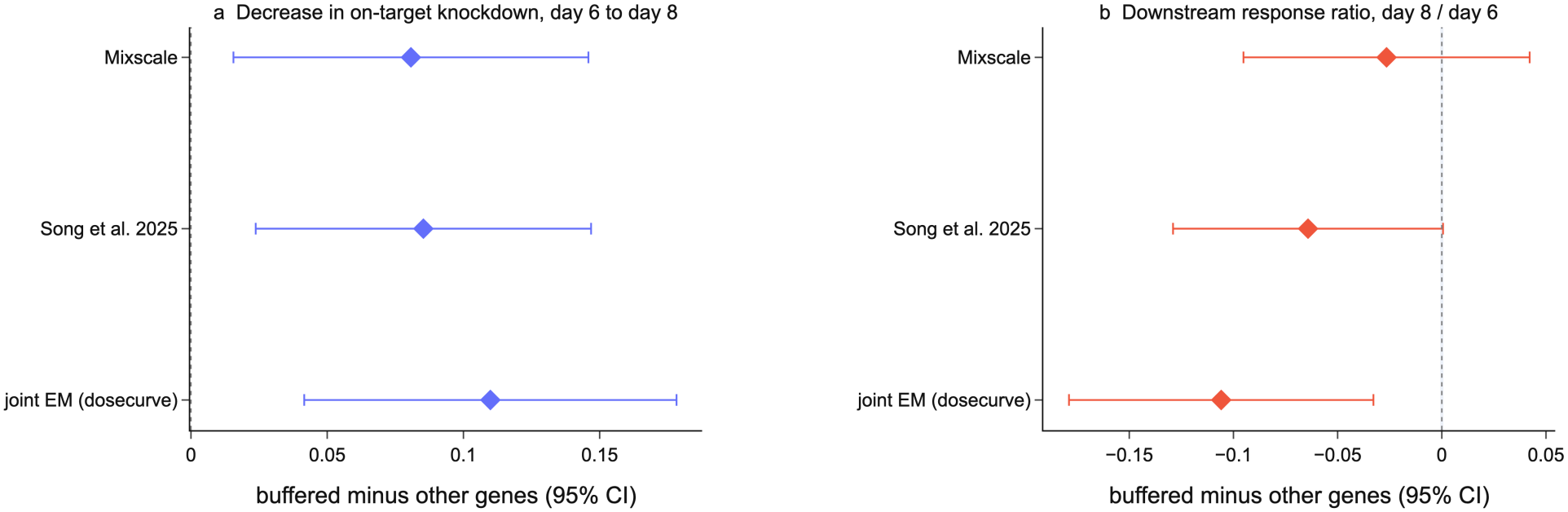
Change between day 6 and day 8 for genes labelled buffered. Differences between genes labelled buffered and other genes in the K562 essential-gene screen, from linear models adjusted for Chronos, the day 6 response magnitude, the number of cells, the number of differentially expressed genes and the day 6 knockdown, with 95% confidence intervals. **a** Decrease in on-target knockdown from day 6 to day 8 (positive values, larger decrease). **b** Ratio of the day 8 to the day 6 downstream response.

### Cell numbers in a 24-hour drug atlas do not track drug killing

Applying the trimming bound to single-cell drug screens [48, 49] requires cell numbers that reflect killing by the drug, and cell numbers also depend on how fast cells divide during the assay [50]. Tahoe-100M pools 50 cancer cell lines in each well and profiles them 24 hours after treatment [51]. We therefore tested whether its cell numbers track viability measured independently in the PRISM screen [52]. The share of each line in a well, relative to its share in the dimethyl sulfoxide wells of the same plate, did not correlate with the PRISM viability of the same line under the same drug and dose. The rank correlation was 0.005 (P = 0.63, 8,581 well and line pairs, 126 drugs) (Additional file 1: Fig. S1a). The total number of cells per well did not decrease with dose either (median 0.82, 0.74 and 1.06 times the plate mean of control wells at 0.05, 0.5 and 5 µM). The two control wells of one plate differed by up to 2.6-fold (Additional file 1: Fig. S1b). Cell numbers at 24 hours therefore cannot estimate the surviving fraction S, and the bound was not applied to drug perturbations.

**Additional file 1: fig S1.**
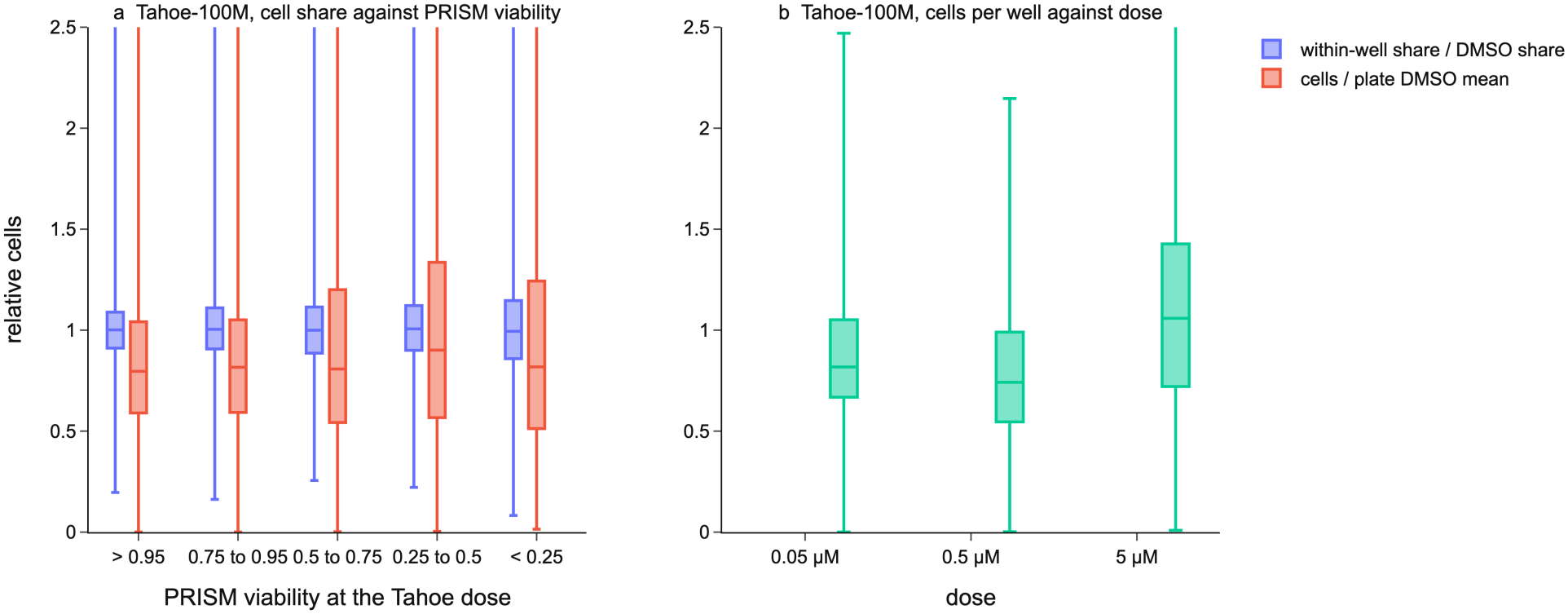
Cell numbers in Tahoe-100M. **a** Relative share of each cell line in a well (blue) and its cells relative to the control wells of the plate (red), by PRISM viability of the same line under the same drug and dose. **b** Cells per well relative to the control wells of the plate, by dose.

## Discussion

The cells profiled in single-cell CRISPR interference screens are the survivors of a selection that increases with the essentiality of the target gene. Between day 6 and day 8 in K562 cells, on-target knockdown and the downstream response decreased for essential genes and not for non-essential genes with the same guides. A timecourse harvested on one day showed the same weakening of knockdown in surviving cells. In five of seven screens, selective survival alone could explain a median of 13% to 99% of the observed transcriptional shift of the most essential genes, and none of the shift of non-essential genes. The bias is therefore not confined to one screen or one platform, and it grows with the requirement of the target gene for growth.

The bias acts in two directions, and both affect how atlases are read. Removing cells with near-complete knockdown reduces the measured downstream response of essential genes. This matters when response magnitude is used to rank regulators or to compare genes across cell lines [13]. Retaining cells in a particular state can produce part of a signature that reflects tolerance to the perturbation. This matters when signatures are clustered into complexes or used as training targets for predictive models [19, 20]. A model trained on these profiles learns the response of cells that tolerated partial knockdown. Benchmarks have reported that such models rarely outperform simple baselines [20, 53, 54], and that common metrics reward systematic differences between perturbed and control cells, which can arise from selection [55]. A drug that inhibits an essential protein completely acts on all cells. The difference between the two is largest for the genes that are of most interest as drug targets in cancer [56, 57].

Dose-response labels are a specific case. A gene is labelled buffered when its response appears at near-complete knockdown, and the cells that define this end of the curve are the ones that disappear over time. In this study, genes labelled buffered by three methods, including a joint model developed by the present authors [47], showed a larger decrease in knockdown between timepoints than other genes with the same essentiality. This association does not show that buffered labels are artefacts, because a gene can be both buffered and essential, and the relation between expression and fitness differs between essential genes [27, 58]. It shows that the labels are measured on a selected sample, and that part of a buffered label can reflect which cells survived. The same limitation applies to all three methods, and none of them corrects for it.

Replogle and colleagues argued that the relative homogeneity of CRISPR interference reduces the selection of unperturbed cells, especially for essential genes [6, 12]. Selection during pooled screens has been described for CRISPR knockout, in which DNA cleavage selects against cells with functional p53 [59, 60]. The present results are consistent with homogeneous knockdown at the time of transduction, but show that selection reappears over the following days for essential genes, as knockdown varies between cells [7, 39] and the cells with near-complete knockdown stop dividing or die. The absence of a gradient in the K562 screen at day 6 and in HepG2 is consistent with selection that accumulates with the number of cell divisions before capture. The sampling day of the HepG2 screen and the doubling times of the lines were not available to test this directly.

These findings suggest three practical recommendations for single-cell perturbation screens. Screens could report, for each perturbation, the number of cells relative to non-essential perturbations, a quantity that requires no additional experiment and identifies the perturbations most exposed to selection. Analyses of essential genes could report the trimming bound alongside each response magnitude, so that users can see how much of it could arise from selection. Screens designed to measure essential genes could sample earlier or at several timepoints, because the comparison of timepoints separates selection from response more directly than any bound. The drug atlas analysis adds a caution to the first step, because at 24 hours cell numbers per well reflected plating and capture more than killing, and a surviving fraction from cell counts was not available there.

Several limitations of this study should be noted. The surviving fraction was estimated from cell numbers relative to non-essential perturbations, and these numbers also vary with guide representation in the library [61]. This variation inflates the bound for perturbations with small downstream responses, which explains why 25% to 39% of non-essential perturbations in the genome-wide screens had an explainable fraction of at least 0.5 although their median was 0. The trimming bound itself is the largest shift that selection could produce if surviving cells resembled controls before selection, so it is an upper limit and not an estimate of the fraction that selection produced [62]. The evidence from a single experiment rests on two essential genes, and at late timepoints on one to three surviving guides, so it supports the direction of the bias but not its size. Finally, HEK293T has no Chronos profile, and its essentiality was taken from other lines.

## Conclusions

Single-cell CRISPR interference screens profile the cells that survive, and for essential genes these cells carry less on-target knockdown and smaller downstream transcriptional responses than the cells that received the guide. Reporting cell depletion and a selection bound for each perturbation would let users of genome-scale atlases distinguish the response of a gene from the selection of the cells in which it is measured.

## Methods

### Data sources

The K562 essential-gene screen (day 6), the K562 genome-wide screen (day 8) and the RPE1 essential-gene screen (day 7) of Replogle and colleagues [12] were obtained from the scPerturb collection [63, 64], together with the published guide libraries and per-perturbation summary statistics published as supplementary data of [12]. The Jurkat and HepG2 essential-gene screens were those of Nadig and colleagues [13]. The X-Atlas/Orion screens of HCT116 and HEK293T cells [14, 65] were read from the public release, which contains raw counts, the guide pair and the target gene of each cell.

The timecourse of Drepanos and colleagues [45, 66] was obtained as filtered count matrices with guide assignments for days 4, 7, 10 and 14 in K562 cells. Tahoe-100M cell metadata [51, 67] were obtained from the public release. Gene effect scores (Chronos) [44, 56, 68] were taken from DepMap Public 24Q4 [69], and dose-response curves from the PRISM Repurposing 19Q4 secondary screen [52, 70], both from the DepMap portal. Cells assigned a single guide or a single guide pair were analysed.

### Essentiality

The essentiality of a target gene was defined as its Chronos gene effect in the screened cell line (K562 ACH-000551, HepG2 ACH-000739, Jurkat ACH-000995, HCT116 ACH-000971). Parental RPE1 cells are not in DepMap, and the mean over the five RPE1 derivatives that are was used. HEK293T has no CRISPR profile in DepMap, and the median over all 1,178 screened lines was used. Genes with a Chronos effect above -0.3 were treated as non-essential when a reference group was needed.

### Response ratio between two timepoints

Expression was summarised as mean counts per 10,000 per perturbation (pseudobulk) for all cells and for two halves formed by alternating the cells of each perturbation in their order in the original count matrix. For each perturbation present in both K562 screens, the log2 fold change of gene *g* against the control cells of the same screen was 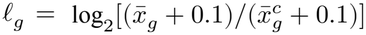 , where 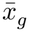 and 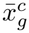 are the mean counts per 10,000 of the perturbed and the control cells. It was computed for the 2,923 genes with a control mean of at least 0.5 counts per 10,000 in both screens, excluding the target gene. For one day 6 half *A*, let *G* be the 200 genes with the largest absolute values of 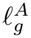 . The direction was the unit vector 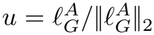 . The day 6 response magnitude was the inner product 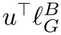 for the other day 6 half *B*, and the day 8 response magnitude was 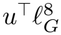 for the day 8 log2 fold change. The ratio of the two was averaged over both assignments of the halves. Choosing genes in one half and measuring in another prevents the choice of genes from inflating the measured magnitude, a form of the winner’s curse [43, 71]. Perturbations were retained when the log2 fold changes of the two day 6 halves correlated above 0.3 over the selected genes and the day 6 response magnitude was positive. The placebo ratio divided the projections of the two day 6 halves. The association with Chronos was tested with Spearman correlation and with a linear model of the log ratio on Chronos, the log day 6 response magnitude and the day 6 on-target knockdown. On-target knockdown was the log2 fold change of the target gene. Guide sequences of the two libraries and the percent knockdown reported by the authors were taken from the supplementary data of [12].

### Timecourse within one experiment

The Drepanos timecourse [45] targeted two essential genes, RPL9 and DCAF13, and 23 non-essential genes with four guides each. Cells with more than 15% mitochondrial counts were excluded, and pseudobulks were formed per guide and day. At day 14, CRISPR knockout and CRISPR interference were sequenced separately, and each guide was compared with the control cells of its own run. Cells per guide were expressed relative to the median of non-essential guides of the same modality and day, and knockdown was the log2 fold change of the target gene in guides with at least 10 cells.

### Trimming bound

For a perturbation with surviving fraction S and a unit direction u in gene space, each cell was scored as *y* = ∑_*j*_ *u*_*j*_ ln(1 + *x*_*j*_), where *x*_*j*_ is the count per 10,000 of gene *j* and *u* is the unit direction defined as above. The observed shift m was the mean score of perturbed cells minus the mean score of control cells. The bound asks how large a difference between perturbed and control cells could arise if the perturbation acted only by removing cells, so that the survivors were the most extreme fraction S of a population that otherwise resembled the controls. The trimming bound [40] was therefore the mean score of the ceil(S n) control cells with the highest scores minus the mean score of all n control cells. This is the largest increase in the mean that could result from keeping a fraction S of cells drawn from the control distribution. The fraction of the shift explainable by selective survival was the ratio of the bound to m, capped at 1. S was the number of cells of the perturbation divided by the median number of cells of non-essential perturbations in the same screen, capped at 1. In the K562 genome-wide screen, this reference group comprised perturbations with a Chronos effect above -0.2.

In the K562 genome-wide screen, u came from the day 6 screen, so the direction and the shift were measured in different cells. In the single-timepoint screens of RPE1, Jurkat, HepG2 and K562 at day 6, u came from one half of the perturbed cells and m was measured in the other half. In the X-Atlas/Orion screens, cells were divided into halves by a hash of the cell barcode, u came from one half, and m was measured in the other. Perturbations were retained when the shift exceeded twice its standard error, or, for X-Atlas/Orion, when the log2 fold changes of the two halves correlated above 0.3 over the selected genes and m was positive. Explainable fractions were summarised as medians within bins of Chronos, with 95% CIs from 1,000 bootstrap samples of perturbations [72].

### Implementation

Scoring all control cells on all perturbation directions is the product of the sparse matrix of transformed counts and the dense matrix of directions, which was computed in Rust. The X-Atlas/Orion data were processed sequentially by the batches of the public release, and per-perturbation sums were accumulated across batches. The code and the source data for all figures are provided in Additional file 2 and archived at Zenodo under the MIT licence [73]. The code is platform independent and uses Python 3.12, R 4.4 and Rust.

### Dose-response labels

Labels of buffered, sensitive or indeterminate for 1,032 genes in the K562 essential-gene screen were taken from a previous analysis that applied the perturbation score method of Song and colleagues [28], Mixscale [38] and a joint expectation-maximisation model [47] to the same screen. The change in on-target knockdown between day 6 and day 8 and the day 8 to day 6 response ratio were regressed on an indicator of a buffered label. The models were adjusted for Chronos, the log day 6 response magnitude, the log number of cells, the logarithm of one plus the number of differentially expressed genes and the day 6 knockdown. Differentially expressed genes were those with a local false sign rate below 0.05 after adaptive shrinkage of the per-gene effects in the joint model [47]. Buffered genes were compared with all other genes for the methods of Song and colleagues and Mixscale, and with indeterminate genes for the joint model, which labelled seven genes sensitive.

### Drug atlas

Cells passing quality control in Tahoe-100M were counted per well and cell line. The relative share of a line was its share of the cells in a well divided by its mean share in the control wells of the same plate. The absolute ratio was its number of cells divided by its mean number in the control wells of the plate. PRISM viability at the Tahoe dose was computed from the four-parameter curve of each drug and line in fits with a coefficient of determination of at least 0.3, averaged over screens, after matching drugs by name and lines by DepMap identifier.

### Statistical analysis

Analyses used Python 3.12 with NumPy 2.0, pandas 2.2, SciPy 1.13 and statsmodels 0.14, and R 4.4 with Seurat 5 to read the timecourse matrices. Correlations are Spearman rank correlations, and P values are two-sided.

### Use of large language models

A large language model (Claude, Anthropic) was used to assist with code and with drafting and editing the text under the direction of the authors, who checked all analyses, numbers and references and take responsibility for the content.

## Declarations

### Ethics approval and consent to participate

Not applicable. The study used publicly available data from human cell lines.

### Consent for publication

Not applicable.

### Availability of data and materials

The datasets analysed during the current study are available in the following public repositories: the K562 and RPE1 screens in the scPerturb collection on Zenodo [64], the Jurkat and HepG2 screens in the Gene Expression Omnibus under accession GSE264667 [13], X-Atlas/Orion [65] and Tahoe-100M [67] on Hugging Face, the timecourse of Drepanos and colleagues on Zenodo [66], and Chronos scores [69] and PRISM dose-response curves [70] from the DepMap portal. The code and the source data supporting the conclusions of this article are included within the article (Additional file 2) and are available in the Zenodo repository [73].

Project name: survivorship-bias-crispr

Project home page: https://github.com/huulocmedvnu/survivorship-bias-crispr Archived version: https://doi.org/10.5281/zenodo.24095889

Operating system(s): Platform independent Programming language: Python 3.12, R 4.4 and Rust

Other requirements: Python and R packages listed in the repository (environment/requirements.txt, environment/r_packages.R)

License: MIT

Any restrictions to use by non-academics: None

### Authors’ contributions

THLT conceived and designed the study, wrote the software, performed the analyses, interpreted the results, wrote the manuscript and approved the final version. NTV contributed to the statistical methodology, checked the analyses, revised the manuscript and approved the final version.

## Acknowledgements

Not applicable.

## Additional files

### Additional file 1

File name: Additional_file_1.pdf

File format: PDF (.pdf)

Title of data: Supplementary figures

Description of data: Fig. S1, cell numbers in Tahoe-100M against PRISM viability and against dose. Fig. S2, cells per perturbation by essentiality in genome-wide screens.

### Additional file 2

File name: Additional_file_2.zip

File format: ZIP archive (.zip)

Title of data: Code and source data

Description of data: Python, R and Rust code for all analyses and figures, the per-perturbation tables from which the figures and reported estimates were computed, and a script that recomputes every number reported in the article from these tables.

