## Additional file 1: supplementary figures and tables for "Survivorship bias in single-cell CRISPR perturbation studies"

Supplementary figures for “Survivorship bias in single-cell CRISPR perturbation studies”.

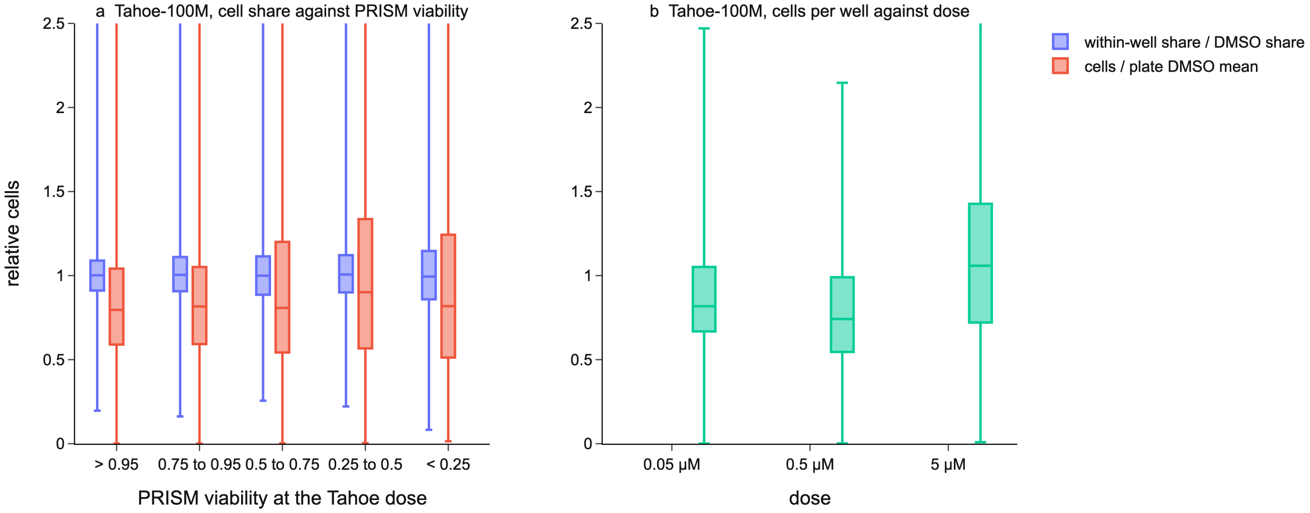


**Fig. S1. Cell numbers in Tahoe-100M.** **a** Relative share of each cell line in a well (blue) and its cells relative to the control wells of the plate (red), by PRISM viability of the same line under the same drug and dose. **b** Cells per well relative to the control wells of the plate, by dose.

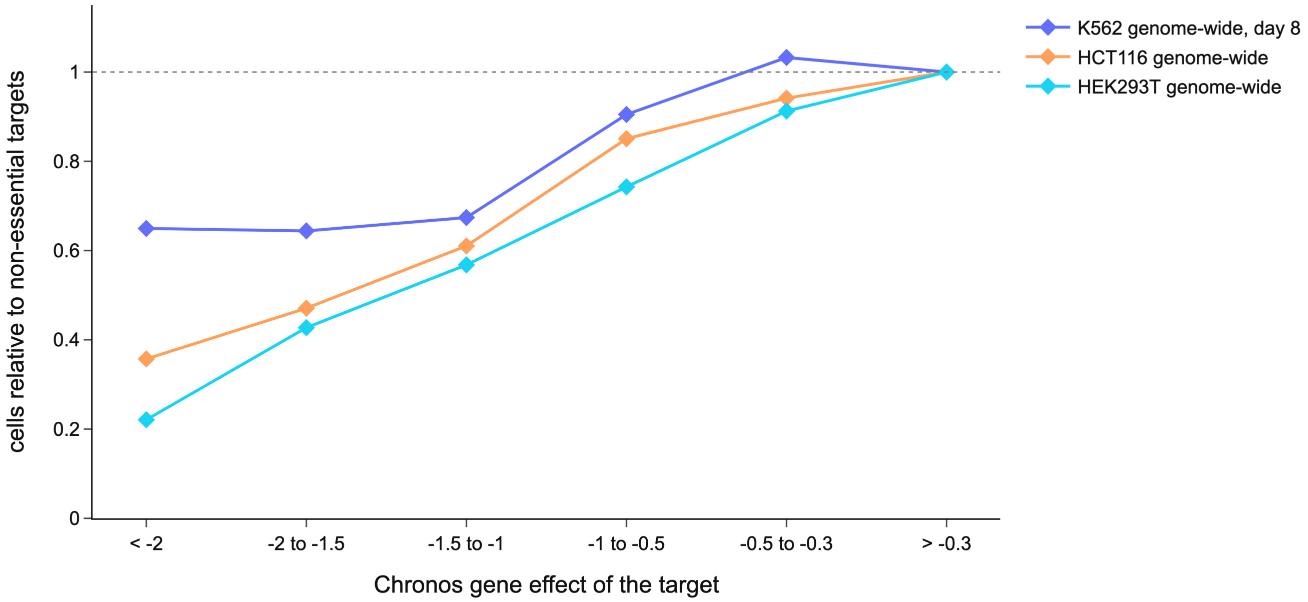


**Fig. S2. Cells per perturbation by essentiality in genome-wide screens.** Median number of cells per perturbation relative to non-essential perturbations, within bins of the Chronos gene effect, for the K562 genome-wide screen and the X-Atlas/Orion screens of HCT116 and HEK293T.
